# Paired protein and regulatory DNA sequences predict TF perturbation responses shared across cellular contexts

**DOI:** 10.64898/2026.11.29.770097

**Authors:** Chikara Mizukoshi, Yasuhiro Kojima, Shintaro Yuki, Zhenan Liu, Shuto Hayashi, Teppei Shimamura

## Abstract

Predicting transcriptional responses to transcription factor (TF) perturbation from protein and regulatory DNA sequences is a challenge for sequence-to-function modeling. It remains unclear whether pairing the protein sequence of a perturbed TF with the regulatory DNA of each responding gene can predict responses when both the TF and the gene are held out from training. These responses also depend on cellular context, which is not fully specified by protein and DNA sequences alone. Here, we developed TF-RISE, a sequence-to-function framework that predicts the mean TF perturbation response across seven human cellular contexts. The model uses the amino acid sequence of the perturbed TF and the DNA sequence surrounding each gene’s transcription start site (TSS). With both TFs and genes held out from training, TF-RISE outperformed a baseline that predicted each gene’s mean response across TF perturbations. Prediction performance decreased when either TF or TSS sequence assignments were shuffled. Prediction improved as responses were averaged across more cellular contexts. Sequence attribution analysis showed correspondence with candidate cis-regulatory elements in DNA and with regulatory regions in TF proteins. These results show that perturbation responses for held-out TFs and genes are partly predictable from paired protein and regulatory DNA sequences.

## Background

Single-cell CRISPR screens have enabled large-scale analysis of gene function and regulatory networks by linking genetic perturbations to their transcriptional responses in individual cells [1, 2, 3]. In transcription factors (TFs) with sequence-specific DNA-binding activity, the amino acid sequence of the DNA-binding domain helps determine which cis-regulatory sequences the TF recognizes [4, 5, 6], and activation domains (ADs) and repression domains (RDs) can modulate transcription through interactions with cofactors [7]. Genome-scale single-cell perturbation atlases are available for diverse human cellular contexts [8, 9, 10, 11, 12]. Comparisons across these contexts have shown that transcriptional responses to the same genetic perturbation include both shared and context-dependent effects [9, 13, 14]. Responses to TF perturbation also depend on baseline expression, chromatin accessibility, and other aspects of cellular context that are not fully specified by protein and DNA sequences alone [9, 13, 14, 15].

Previous work has addressed response prediction for held-out perturbations and cellular contexts [16, 17, 18, 19, 20]. Response profiles for the same perturbation in other cellular contexts can inform prediction in the target context [16, 19]. For perturbations not observed during training, prediction methods have used information on gene function, molecular networks, DNA sequence, protein sequence, or protein structure [17, 18, 21, 22, 23, 24, 25]. Sequence-based perturbation prediction builds on DNA sequence-to-function models that predict gene expression and regulatory activity [26, 27, 28, 29, 30], and protein sequence models that encode structural and functional information from amino acid sequence [31, 32, 33, 34]. Existing methods have combined TF protein sequences with genomic DNA to predict DNA-binding specificity, genomic binding sites, or regulatory targets [35, 36, 37]. Other studies have used DNA or protein sequence to predict transcriptional responses to genetic perturbations [21, 22, 23]. Together, these studies motivate testing whether a model that pairs TF protein sequences with the regulatory DNA of individual genes can predict transcriptional responses when both the perturbed TF and the responding gene are held out from training. A model can predict perturbation responses without using sequence information specific to individual TF–gene pairs. For held-out perturbations, both simple linear models and baselines that use each gene’s mean response have performed comparably to several deep learning methods [38]. Standard evaluation metrics can overstate model performance when predictions capture systematic expression changes shared across perturbations rather than perturbation-specific effects [39]. A sequence-based model should therefore capture TF–gene-specific response patterns beyond average TF and gene effects. Sequence attribution analysis, previously applied to identify candidate cis-regulatory regions [30, 40, 41, 42], could then highlight protein and DNA regions that contribute to these predictions.

Here, we developed TF-RISE (Transcription Factor perturbation Response Inference from paired Sequence Embeddings), a sequence-to-function framework for predicting gene-specific transcriptional responses to TF perturbation. The model uses the amino acid sequence of the perturbed TF and the DNA sequence surrounding each gene’s transcription start site (TSS) to estimate TF and gene main effects and a term that depends on the combination of the two sequences. Because the paired sequences alone cannot account for differences in perturbation responses attributable to cellular state, TF-RISE predicts the mean response of each TF-gene pair across seven human cellular contexts. We evaluated TF-RISE with both TFs and genes held out from training, comparing its predictions with controls based on shuffled TF or TSS sequence assignments. After average TF and gene effects were removed, TF-RISE predictions remained correlated with observed responses averaged across the seven cellular contexts, and these correlations decreased when either sequence assignment was shuffled. Sequence attributions showed correspondence with candidate cis-regulatory elements (cCREs) and TF binding motifs in DNA and with experimentally mapped effector domains and short linear motifs in TF proteins. By pairing TF protein sequences with the regulatory DNA of responding genes, TF-RISE predicts perturbation responses for TFs and genes held out from training and highlights candidate regions in both inputs.

## Results

### TF-RISE models shared TF perturbation responses from paired TF and TSS sequence features

We integrated publicly available CRISPR interference (CRISPRi) Perturb-seq data from four studies covering seven human cellular contexts [8, 9, 10, 11]. Within each context, we generated separate pseudobulk profiles for each TF perturbation and for control cells and normalized them to counts per million (CPM). In total, 510 TF perturbations and 6,531 genes were common to all seven contexts. For each TF–gene pair, we calculated the log_2_ fold change relative to control in each context and averaged these values across the seven contexts to construct a shared response matrix for 3,330,810 pairs (Fig. 1a). Model inputs were derived from the full-length amino acid sequence of the perturbed TF and the DNA sequence surrounding the TSS of each gene.

**Figure 1.**
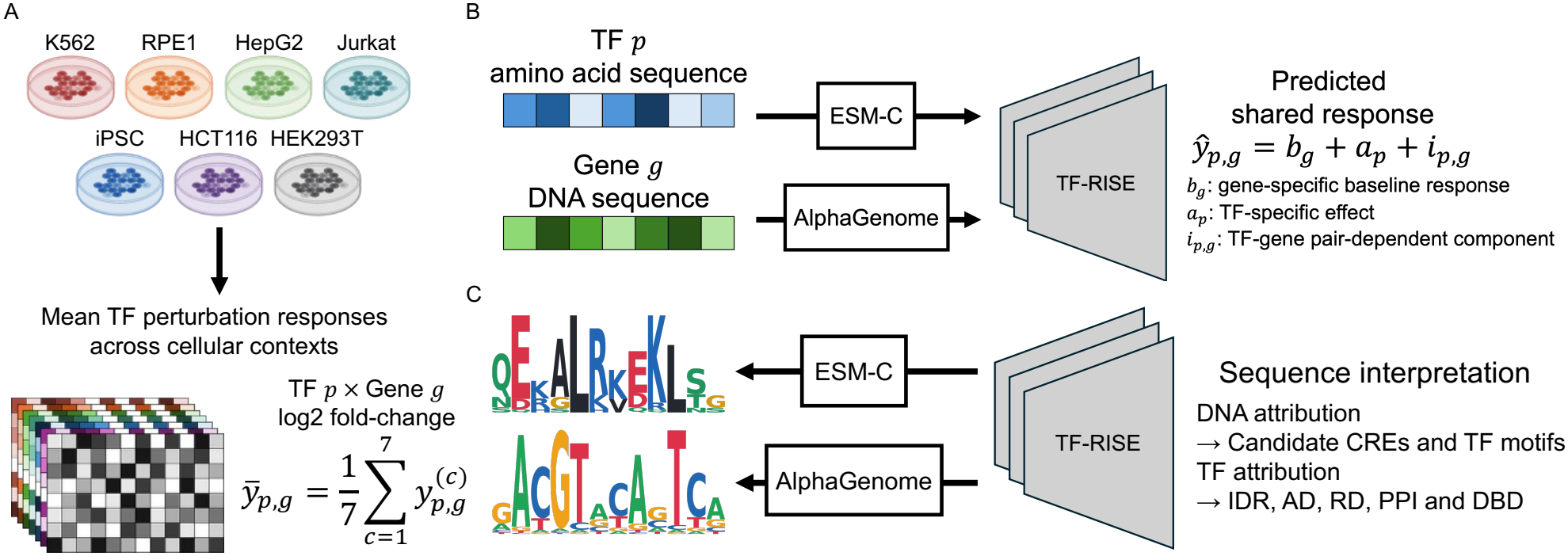
Overview of TF-RISE for sequence-based prediction and attribution of TF perturbation responses shared across cellular contexts. **A**, Single-cell expression profiles were aggregated into pseudobulk CPM profiles for each TF perturbation in each of seven human cellular contexts. The shared response for each TF–gene pair was defined as the mean log_2_ fold change relative to control across the seven contexts. **B**, TF-RISE uses ESM-C to encode the amino acid sequence of the perturbed TF *p* and AlphaGenome to encode the DNA sequence surrounding the TSS of gene *g*. It predicts the shared response from these sequence features. The prediction is written as *ŷ*_*p,g*_ = *b*_*g*_ + *a*_*p*_ + *i*_*p,g*_, where *b*_*g*_ is the gene-specific baseline response, *a*_*p*_ is the TF-specific effect, and *i*_*p,g*_ is the TF–gene pair-dependent term. **C**, Sequence attribution maps the TF–gene pair-dependent term to individual amino acid residues in the TF and nucleotides in the TSS-centered DNA sequence. DNA attributions are used to assess correspondence with cCREs and recover TF motifs, whereas protein attributions are evaluated against annotations of IDRs, ADs, RDs, short linear motifs that mediate protein–protein interactions (PPI), and DNA-binding domains (DBDs).

We developed TF-RISE to predict the shared response from these inputs (Fig. 1b). To distinguish responses that depend on the TF–gene pair from average TF and gene effects, the model includes a gene-specific term *b*_*g*_, a TF-specific term *a*_*p*_, and a TF–gene pair-dependent term *i*_*p,g*_ (Supplementary Fig. S1a). TF-RISE predicts the gene-specific term from AlphaGenome features of DNA surrounding the TSS, the TF-specific term from ESM-C features of the full-length TF sequence, and the TF–gene pair-dependent term from both feature sets. For test-set TF–gene pairs, the final prediction is the sum of these three terms, *ŷ*_*p,g*_ = *b*_*g*_ + *a*_*p*_ + *i*_*p,g*_.

To assess the effect of encoder choice, we compared validation predictions from four DNA encoders using ESM-C 6B as the protein encoder and ten protein encoders using AlphaGenome as the DNA encoder. AlphaGenome yielded the highest pooled Pearson *r* and *R*^2^ among the DNA encoders for both the raw responses and the residuals obtained after removing average TF and gene effects (Supplementary Fig. S2a,b). Among protein encoders, ESM-2 3B ranked highest on both metrics for raw responses (Supplementary Fig. S2c), and ESM-C 6B ranked highest on both for residual responses (Supplementary Fig. S2d). We therefore selected ESM-C 6B based on its performance on the residual responses.

For both encoder selection and test-set evaluation, we used five TF groups defined by full-length amino acid sequence similarity and five chromosome-based gene splits to reduce information leakage (Fig. 2a). The model was trained on pairs of training-set TFs and genes and evaluated on pairs of test-set TFs and genes. We shuffled TF feature assignments in one control and TSS feature assignments in the other. In both controls, assignments were shuffled separately within the training, validation, and test sets, with response values unchanged. The evaluation tested whether TF-RISE could predict the seven-context shared response for TFs and genes not used in training and whether those predictions relied on the correct TF and TSS feature assignments.

**Figure 2.**
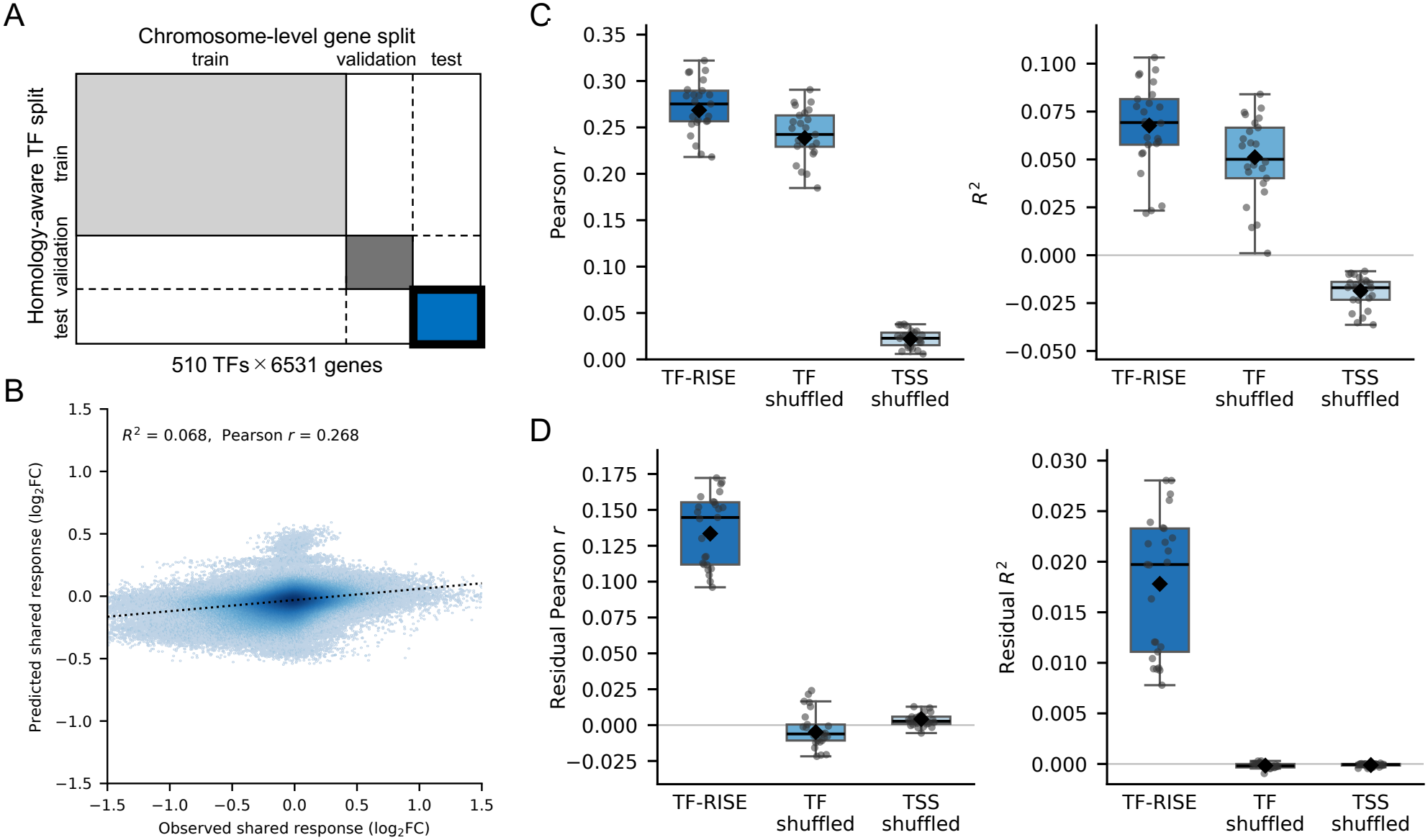
TF-RISE predicts shared responses for held-out TFs and genes. **A**, TFs were divided into five groups based on full-length amino acid sequence similarity, and genes were assigned to training, validation, and test sets using five chromosome-based splits. The black outline marks the test pairs for which both the TF and the gene were excluded from training. **B**, Observed shared responses versus total predictions (*b* + *a* + *i*) for 510 TFs and 6,531 genes. All 3,330,810 TF–gene pairs were used to calculate performance metrics and fit the regression line. **C**, Pearson *r* and *R*^2^ for TF-RISE and controls with shuffled TF or TSS sequence assignments. **D**, Residual Pearson *r* and *R*^2^ after removing average TF and gene effects separately from the observed responses and total predictions within each test set. In C and D, each point represents one of the 25 test sets formed by combining the five TF groups with the test genes from each chromosome-based split. Boxes show the interquartile range, with a line at the median, and black diamonds show metrics calculated across all TF–gene pairs.

### TF-RISE predicts shared responses for held-out TFs and genes

We evaluated whether TF-RISE could predict responses shared across seven contexts for test-set TFs paired with test-set genes (Fig. 2a). Across these pairs, the predictions were positively correlated with the observed responses, with Pearson *r* = 0.268 and *R*^2^ = 0.068 (Fig. 2b). Adding the TF-specific term improved prediction, and the TF–gene pair-dependent term provided a further gain (Supplementary Fig. S1b). We then compared TF-RISE with TF- and TSS-shuffled controls to test whether performance depended on the correct feature assignments (Fig. 2c). The model achieved higher Pearson *r* and *R*^2^ than either control. TF shuffling reduced performance, whereas TSS shuffling reduced both Pearson *r* and *R*^2^ to near zero. Finally, we removed average TF and gene effects separately from the observed responses and predictions within each of the 25 test sets. We then repeated the comparison using these residuals (Fig. 2d). TF-RISE still outperformed both shuffled controls (pooled Pearson *r* = 0.133, *R*^2^ = 0.018). These predictions captured TF–gene pair-dependent response patterns beyond the mean response of each TF or gene, even when both the TF and the gene were excluded from training.

We next compared TF-RISE with four existing perturbation-response methods (GenePert, TxPert, GEARS, and CPA). These four methods predict responses for a fixed set of training genes, so we evaluated all methods on held-out TFs paired with those genes (Supplementary Fig. S3a). TF-RISE achieved pooled Pearson *r* = 0.364 and *R*^2^ = 0.133 for raw responses (Supplementary Fig. S3b), and *r* = 0.139 and *R*^2^ = 0.019 after removal of TF and gene mean effects (Supplementary Fig. S3d). For both raw and residual responses, TF-RISE outperformed GEARS and both CPA configurations, but GenePert and TxPert gave more accurate predictions (Supplementary Fig. S3c,d). GenePert uses gene descriptions and TxPert uses knowledge graphs. Neither can predict the response of a gene outside its training set. TF-RISE uses the protein sequence of the perturbed TF and the DNA sequence surrounding each gene’s TSS as inputs, allowing prediction for pairs in which both the TF and the gene were excluded from training.

### Integrating more cellular contexts improves sequence-based prediction of shared TF perturbation responses

We trained TF-RISE on shared responses defined from every combination of the seven cellular contexts to assess how the number of contexts affected sequence-based prediction (Fig. 3a). Prediction improved as more contexts were used to define the shared response. Across the seven single-context analyses, mean Pearson *r* was 0.149 and mean *R*^2^ was 0.028. With all seven contexts integrated, Pearson *r* reached 0.268 and *R*^2^ reached 0.068 (Fig. 3b). TF-RISE also achieved higher Pearson *r* and *R*^2^ than either shuffled control for every context combination. After we removed average TF and gene effects as in Fig. 2d, mean Pearson *r* and mean *R*^2^ for the residual responses also increased with the number of integrated contexts (Supplementary Fig. S4a).

**Figure 3.**
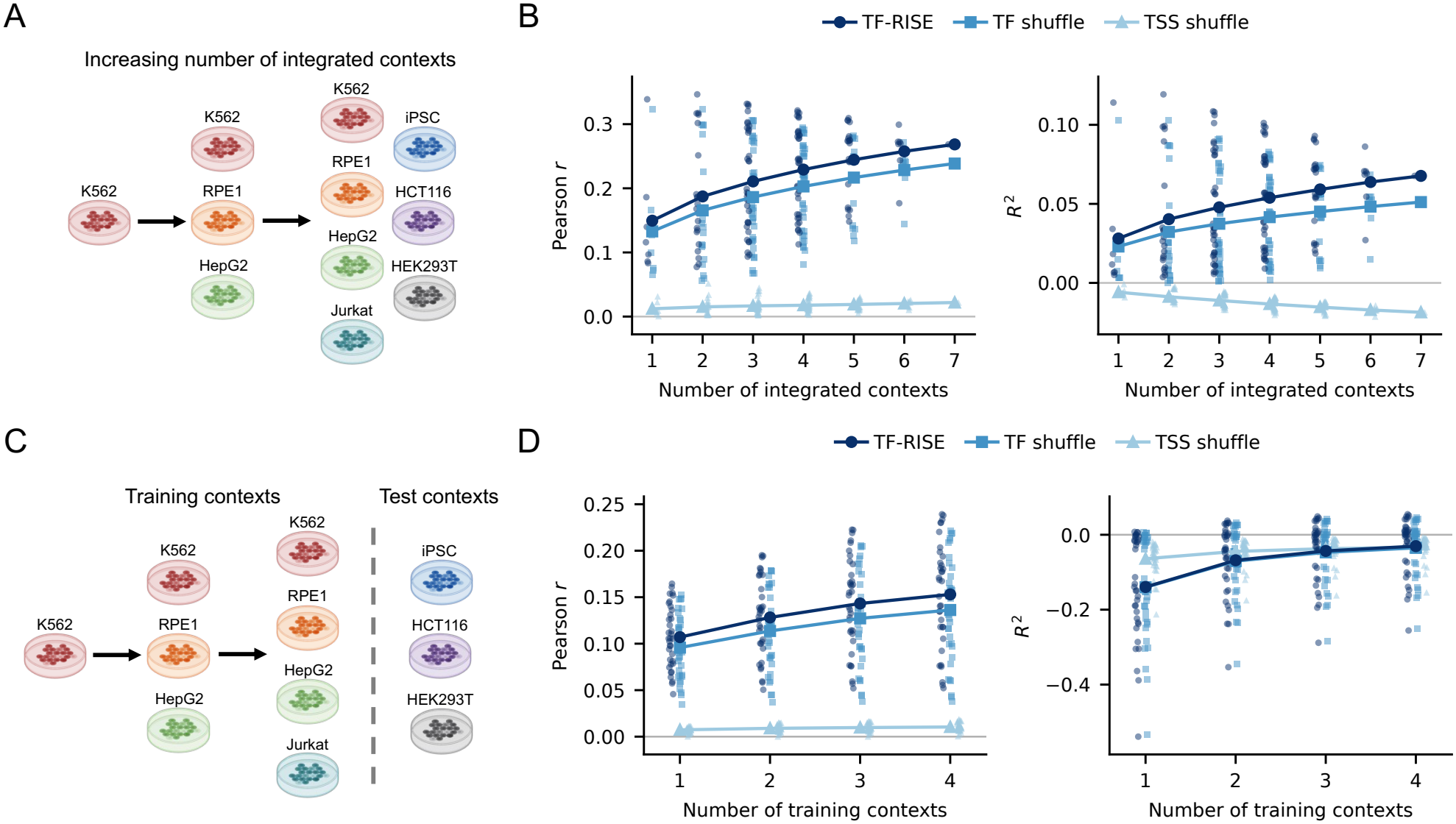
Shared TF perturbation responses become more predictable as more contexts are integrated. **A**, TF-RISE was trained on shared responses defined from all combinations of one to seven cellular contexts. **B**, Pearson *r* and *R*^2^ for predictions of shared responses defined from one to seven contexts. Points show individual context combinations, and lines show the mean for each number of contexts. Mean performance improved as more contexts were integrated, and TF-RISE outperformed both shuffled controls on both metrics for every context combination. **C**, TF-RISE was trained on shared responses from one to four cellular contexts. Predictions were evaluated against responses averaged across three contexts excluded from training. **D**, Pearson *r* and *R*^2^ for predictions of responses averaged across three contexts excluded from training. Mean Pearson *r* increased with the number of training contexts and was higher for TF-RISE than for either control in every evaluation set.

To test whether adding training contexts improved prediction when the evaluation target was held fixed, we compared TF-RISE predictions with responses averaged across three contexts that did not overlap the training contexts (Fig. 3c). Mean Pearson *r* increased from 0.107 with one training context to 0.153 with four (Fig. 3d). For every three-context evaluation set, TF-RISE achieved higher mean Pearson *r* than either shuffled control. By contrast, mean *R*^2^ remained negative even with four training contexts, and TF-RISE did not consistently outperform the controls on this metric. For each of the 35 evaluation sets, mean residual Pearson *r* and mean residual *R*^2^ increased with the number of training contexts (Supplementary Fig. S4b). Across both analyses, integrating more contexts improved sequence-based prediction of the shared response and increased correlations with responses in contexts not used for training.

### TF-RISE DNA attributions highlight cis-regulatory elements and recover motifs of perturbed TFs

To test whether DNA regions that contribute to TF-RISE predictions overlap annotated cis-regulatory elements, we calculated nucleotide-level attributions for the TF–gene pair-dependent term across the DNA sequence surrounding each TSS (Fig. 1c). Cis-regulatory elements, including promoters and enhancers, provide binding sites through which TFs regulate gene transcription. We used ENCODE candidate cis-regulatory element (cCRE) annotations from SCREEN v4, which are based on chromatin accessibility, histone modifications, and TF binding [43]. We assessed whether DNA attribution scores were higher in cCREs than in non-cCRE regions using the area under the receiver operating characteristic curve (AUROC). We performed separate comparisons for promoter-like signatures (PLS), proximal enhancer-like signatures (pELS), distal enhancer-like signatures (dELS), and all cCREs combined. Mean AUROC exceeded 0.5 in all four comparisons (Fig. 4a). Attribution scores distinguished promoter-like regions from non-cCRE regions most clearly (mean AUROC, 0.796), followed by proximal and distal enhancer-like regions (0.684 and 0.627, respectively). Across all four TSS distance bins, cCREs tended to have higher attribution scores than non-cCRE regions in the same bin (Fig. 4b). This enrichment extended to the most distant bin, indicating that TF-RISE can highlight regulatory DNA far from the TSS.

**Figure 4.**
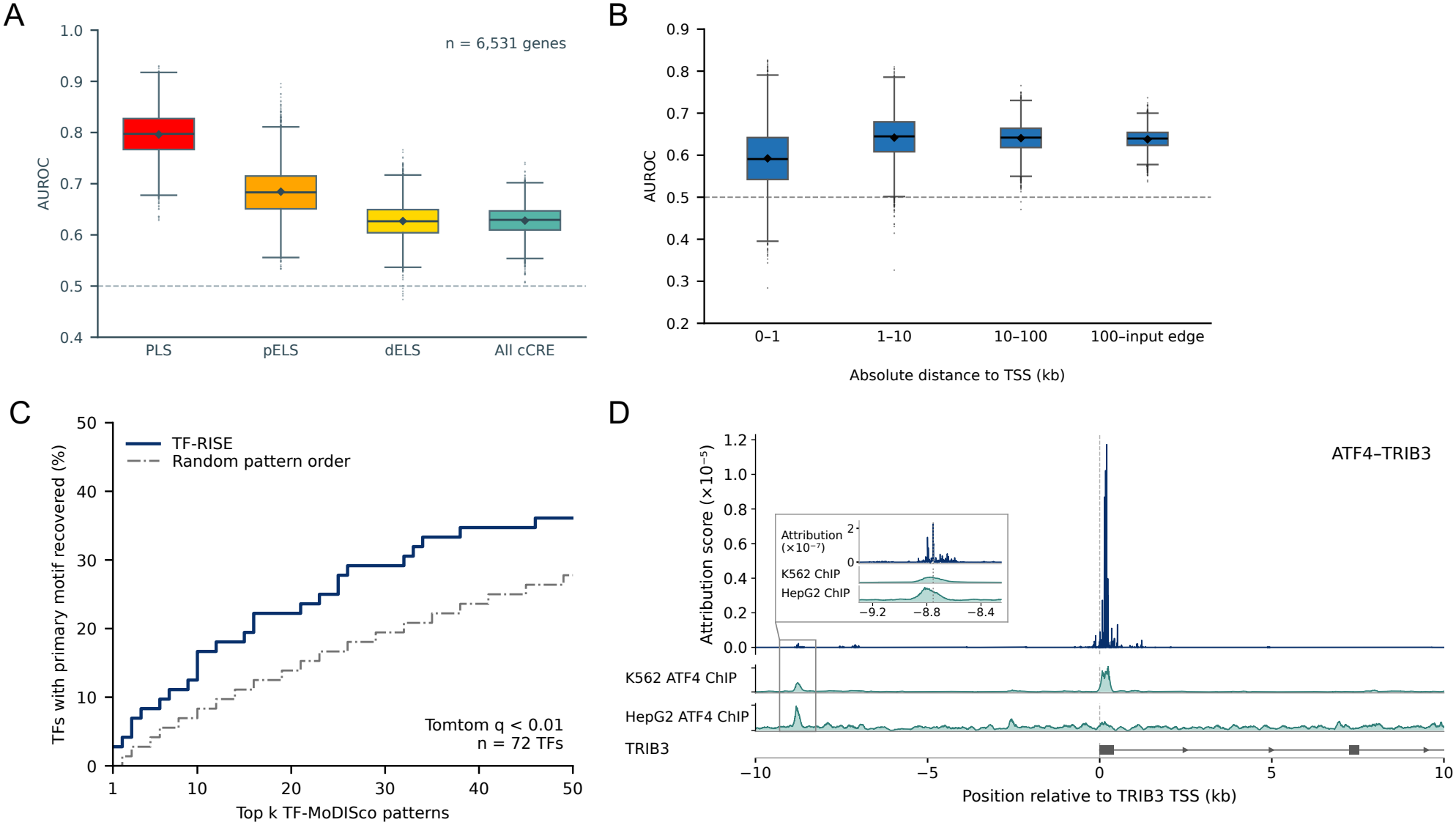
TF-RISE DNA attributions highlight cCREs and recover motifs of perturbed TFs. **A**, DNA attribution scores in SCREEN v4 PLS, pELS, dELS, and all cCRE regions were compared with those in non-cCRE regions using AUROC. AUROCs were calculated for each TF–gene pair and averaged across TFs for each gene. **B**, AUROCs for cCREs versus non-cCRE regions within each TSS distance bin. **C**, Cumulative recovery of the corresponding primary motifs among the top 50 ranked TF-MoDISco patterns for 72 perturbed TFs. Motif matches were defined by Tomtom *q <* 0.01, and the observed recovery was compared with the median recovery after randomizing pattern order. **D**, DNA attribution for the ATF4–TRIB3 pair and ATF4 ChIP-seq profiles from K562 and HepG2 across 20 kb centered on the TRIB3 TSS.

To assess whether DNA attributions capture the binding motifs of the perturbed TFs, we used TF-MoDISco [44, 45] to identify sequence patterns from signed DNA attributions for 72 perturbed TFs. We then used Tomtom to compare these patterns with motifs from HOCOMOCO v14 CORE [46]. We ranked TF-MoDISco patterns by the number of short DNA segments (seqlets) grouped into each pattern. Motifs of the perturbed TFs tended to be recovered at earlier ranks with this ranking than with random pattern ordering (Fig. 4c). Among the top 50 patterns, we recovered the primary motif for 26 of the 72 perturbed TFs (36.1%).

We next asked whether DNA regions highlighted by TF-RISE for an individual TF–gene pair overlap regions bound by the perturbed TF. We compared the ATF4–TRIB3 attribution profile with ATF4 ChIP-seq profiles at the TRIB3 locus. Previous studies showed that ATF4 binds a response element in the human TRIB3 promoter and activates TRIB3 transcription during endoplasmic reticulum stress and amino acid deprivation [47, 48]. Reporter assays further showed that increasing the copy number of this element strengthens the promoter response to ATF4 [49]. The strongest attribution peak near the TRIB3 TSS fell within this known ATF4-responsive element, where ChIP-seq also detected ATF4 binding in K562 cells. A smaller attribution peak about 8.8 kb upstream overlapped a region bound by ATF4 in both K562 and HepG2 cells (Fig. 4d).

Across genes, TF-RISE assigned higher attribution scores to annotated regulatory elements both near and far from the TSS. The recovery of known binding motifs for a subset of perturbed TFs and the overlap with measured ATF4 binding illustrate how TF-RISE can link a predicted perturbation response to regulatory DNA recognized by the perturbed factor.

### TF-RISE protein attributions across five classes of annotated regions

We next calculated residue-level attributions for the TF–gene pair-dependent term (*i*) across the full-length sequence of each TF (Fig. 1c). Intrinsically disordered regions (IDRs) lack a stable folded structure and can mediate interactions with transcriptional cofactors [50]. Activation domains (ADs) and repression domains (RDs) promote and suppress transcription, often by recruiting coactivators and corepressors, respectively [7]. We also examined short linear motifs with experimentally supported roles in protein–protein interactions (PPIs) [51] and DNA-binding domains (DBDs), through which TFs recognize cis-regulatory sequences [4, 52]. For each TF and each of the five annotations, we compared attribution scores in annotated residues with those in the rest of the sequence. Mean AUROCs were 0.546 for IDRs, 0.554 for ADs, 0.519 for RDs, 0.556 for short linear motifs, and 0.462 for DBDs (Fig. 5a).

**Figure 5.**
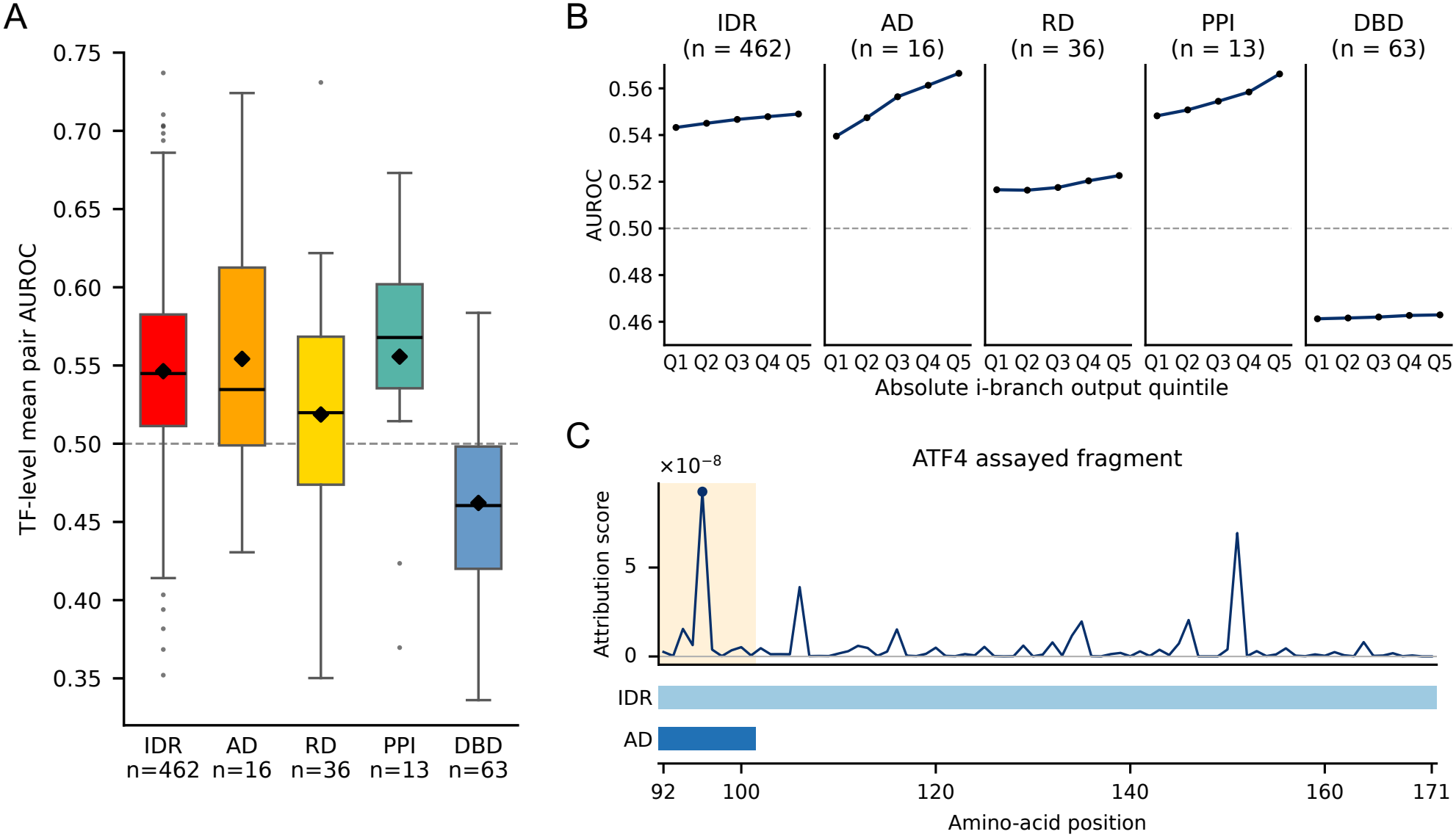
TF-RISE protein attributions across five classes of annotated regions. **A**, Residue-level attribution scores in predicted intrinsically disordered regions (IDRs), activation domains (ADs), repression domains (RDs), short linear motifs that mediate protein–protein interactions (PPI), and DNA-binding domains (DBDs) were compared with those in the rest of each TF sequence using AUROC. AUROCs were calculated for each TF–gene pair and averaged across all 6,531 genes. **B**, Mean AUROCs for all five annotations after dividing genes into five groups of approximately equal size according to the absolute value of the predicted TF–gene pair-dependent term (*i*). Groups were defined separately for each TF and each chromosome-based gene test set, with Q1 containing the lowest values and Q5 the highest. **C**, Residue-level attribution along the assayed ATF4 fragment, shown with the IDR and the AD segment mapped by deletion scanning [7].

The mean AUROC for DBDs was below 0.5, which could reflect that the *i* branch is trained to predict signed residual changes in gene expression. In reporter assays, the strength of transcriptional activation or repression varied among protein fragments recruited through a common DBD [7]. Because this branch predicts the component of the expression change specific to each TF–gene pair, its residue-level attributions may reflect the contributions of ADs and RDs to transcriptional output more readily than those of DBDs to target recognition. We divided genes into five groups according to the absolute value of the predicted TF–gene pair-dependent term (*i*). For all five annotations, mean AUROC was higher in the highest group than in the lowest group (Fig. 5b). The largest differences were observed for ADs (0.566 versus 0.540) and short linear motifs (0.566 versus 0.548). For IDRs, RDs, and DBDs, the differences were each less than 0.01. Attributions highlighted Ads and short linear motifs more clearly in TF–gene pairs with larger absolute *i* values.

DelRosso et al. [7] identified ADs in a reporter screen and used deletion scanning to map the sequences required for activation. Among the 16 TFs evaluated for AD attribution, we selected ATF4 because its fragment showed the highest reporter activity before deletion. The strongest TF-RISE attribution peak in this fragment overlapped the experimentally mapped AD segment (Fig. 5c). These results suggest that TF-RISE can support the functional analysis of TF proteins by highlighting regions of the TF sequence that contribute to the model’s predictions of gene expression changes.

## Discussion

Our results show that part of the TF perturbation response averaged across cellular contexts can be predicted from paired protein and regulatory DNA sequences. TF-RISE made these predictions even when neither the TF nor the gene had been used to train the response model. Predicting responses for unseen TF–gene pairs does not by itself establish that a model captures responses specific to each pair. Previous benchmarks have shown that baselines based on the mean response across perturbations can outperform deep learning models [38, 39]. In TF-RISE, predicting each gene’s mean response across TF perturbations from its TSS sequence also contributed to performance. Observed and predicted responses were positively correlated after average TF and gene effects were removed from both, and these correlations decreased when TF or TSS sequence assignments were shuffled. These results indicate that the paired protein and regulatory DNA sequences help predict TF–gene pair-dependent variation in perturbation responses beyond those average effects.

Averaging responses across contexts improved prediction from sequence. For a given TF–gene pair, the protein and DNA sequence inputs are the same across contexts and cannot account for differences in the response due to cell state. To focus on changes shared across contexts, we used each pair’s mean response across those contexts as the prediction target. Adding contexts did not increase the number of TF–gene pairs, but allowed the mean response for each pair to be calculated from more measurements. Correlations also improved as more training contexts were included, even when the evaluation contexts were held fixed and excluded from training. This improvement therefore did not depend on changes in the evaluation target. We observed the same trend after removing average TF and gene effects. Averaging may have reduced the influence of context-specific effects and measurement variation in the training responses, helping the model learn relationships between sequence and response that were less dependent on any one training context.

We examined sequence attributions for the TF–gene pair-dependent term (*i*). DNA attributions highlighted candidate cis-regulatory elements and recovered known binding motifs for a subset of perturbed TFs. At the TRIB3 locus, regions highlighted by TF-RISE overlapped experimentally measured ATF4 binding. Protein attributions were enriched in predicted intrinsically disordered regions, activation domains mapped in protein-fragment assays [7], and short linear motifs involved in protein–protein interactions [51]. The response model was trained on expression changes after perturbation of endogenous TFs, without using the locations or functions of these regions as training labels. These findings suggest that sequence models trained on expression responses to TF perturbation can identify candidate functional regions in proteins and regulatory DNA.

Although TF-RISE provides a sequence-to-function framework for predicting shared perturbation responses and highlighting candidate functional regions, it has several limitations. Predictions were still correlated with observed responses after average TF and gene effects were removed, but the accuracy of individual response estimates was limited. For responses averaged across held-out contexts, correlations improved as more training contexts were included, although mean R^2^ for the raw responses remained negative. Sequence attribution can highlight candidate regions contributing to the predictions, while protein attribution scores do not fully distinguish annotated functional regions from the rest of each TF sequence or confirm the regulatory roles of the regions they highlight. TF-RISE also uses the same sequence inputs across contexts without information about cellular state, so it cannot distinguish context-specific responses for a given TF–gene pair. Future models could improve predictions for individual contexts by estimating the shared response from sequence and modeling context-specific deviations from that response using information beyond sequence.

## Methods

### Overview

TF-RISE predicts transcriptional responses to TF perturbation from the full-length protein sequence of the perturbed TF and the DNA sequence surrounding the TSS of each response gene. We defined the shared response as the mean response across seven human cellular contexts and evaluated predictions for TF–gene pairs in which both the TF and the gene were excluded from training of the response model. We assessed the information captured by the model using shuffled sequence assignments, alternative sequence encoders, and comparisons with existing perturbation-response methods. We also evaluated how integrating cellular contexts affected prediction and compared sequence attributions with annotations of regulatory DNA and protein regions.

### Perturbation data and cell selection

We used publicly available CRISPRi Perturb-seq data for K562 and RPE1 [8], HepG2 and Jurkat [9], KOLF2.1J-derived induced pluripotent stem cells [10], and HCT116 and HEK293T from X-Atlas [11]. Based on the assignments supplied with each dataset, we retained non-targeting control cells and cells assigned to a single perturbation target. Guide RNAs targeting the same gene were grouped under a common target name, and TF names were harmonized using TFCheckpoint2 [53].

Before pseudobulk aggregation, we applied Mixscale [13] separately within each cellular context. For this step, single-cell counts were normalized to 10,000 counts per cell and transformed using the natural logarithm of one plus the normalized count. We selected highly variable genes using the Seurat dispersion method in Scanpy 1.12.1 with default settings and calculated 50 principal components.

Perturbation signatures and Mixscale scores were calculated using the default parameters of the pertpy 1.1.1 implementation. We retained cells with nonnegative Mixscale scores and all non-targeting control cells. Cells without a score were also retained if too few differential-expression markers were available or the perturbation direction vector was zero.

We retained TF perturbations with more than 10 cells remaining in each cellular context after filtering, yielding 510 perturbations shared across all seven contexts. Mixscale scores were used only for cell selection. The response values were calculated from the original counts of the retained cells. The numbers of cells contributing to the final response matrix are shown in Table 1.

**Table 1.** Cells used to construct the shared response matrix after Mixscale filtering. Perturbed-cell counts are restricted to the 510 TF perturbations present in all seven cellular contexts.

| Cellular context | TF-perturbed cells | Non-targeting control cells |
|---|---|---|
| K562 | 102,902 | 75,328 |
| RPE1 | 50,922 | 11,485 |
| HepG2 | 30,897 | 4,976 |
| Jurkat | 55,442 | 12,013 |
| KOLF2.1J iPSC | 75,429 | 146,747 |
| HCT116 | 70,590 | 165,948 |
| HEK293T | 91,497 | 219,049 |

### Pseudobulk profiles and shared responses

Within each cellular context, raw counts were summed over the retained cells assigned to each TF perturbation. Non-targeting control cells were pooled separately. In the X-Atlas datasets, count columns with the same gene name were summed before CPM normalization. If *N*_*c,p,g*_ denotes the resulting count for gene *g*, TF perturbation *p*, and context *c*, CPM values were calculated as

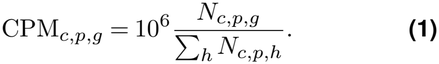

The denominator included all measured genes before selection of the response genes. Within each context, genes were retained if their CPM exceeded 2 in at least one eligible perturbed pseudobulk profile. Control profiles were excluded from this expression filter. We retained genes that passed this filter in all seven contexts and belonged to a predefined gene set with assigned TSSs and available DNA sequence representations, yielding 6,531 response genes.

Taking *p* = 0 to denote the non-targeting control, we defined the perturbation response as

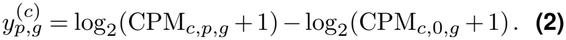

For a nonempty set of cellular contexts *S*, the shared response was

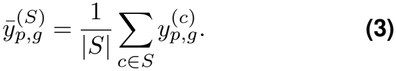

Each context contributed equally, irrespective of its cell count. The seven-context analysis contained 510 TFs and 6,531 genes, or 3,330,810 TF–gene pairs. The model received sequence features without cellular-context labels or measurements of the target cell state.

### Protein and DNA sequence representations

We assigned one full-length amino acid sequence to each TF. Dataset-specific sequence annotations and cross-references to TFAtlas, Ensembl GRCh38 release 114, and UniProt were used to resolve gene identities [54, 55, 56]. The same sequence was used for feature extraction, TF grouping, and protein attribution analysis. Each full-length TF sequence was encoded as a single input with ESM-C 6B [57]. We averaged the final-layer residue representations after excluding special tokens, giving a 2,560-dimensional feature vector *x*_*p*_ for each TF.

For each response gene, we used a fixed TSS from Ensembl GRCh38 release 114 (except for AC018521.5, for which we used GENCODE v29) and extracted a 1,048,576-bp sequence from the GRCh38 primary assembly. For a TSS at one-based coordinate *t*_*g*_, the input corresponded to the zero-based half-open interval [*t*_*g*_ −524288, *t*_*g*_ + 524288). Sequences were kept in the reference-genome orientation, regardless of the gene’s strand. Positions outside chromosome boundaries were padded with N. Both N and other non-ACGT characters were encoded as all-zero vectors.

We used the official JAX implementation of the AlphaGenome all-folds model for DNA feature extraction and differentiation through the encoder [28, 58]. We averaged the embeddings for the four central 128-bp bins (zero-based indices 4094–4097) to obtain a 3,072-dimensional feature vector *z*_*g*_. These embeddings summarize the central 512 bp in the context of the complete input sequence. The parameters of both sequence encoders were kept fixed, and the extracted features were stored in 32-bit floating-point format.

### TF and gene splits

We used GraphPart to divide the 510 TFs into five groups based on full-length protein sequence similarity [59]. Global sequence identity was calculated as the number of identical residues divided by the full alignment length, including terminal gaps. We used a 30% identity threshold between groups. Each group contained 102 TFs.

We considered all 20 assignments of the five TF groups, with one group for testing, another for validation, and the remaining three for training. For genes, we used five chromosome-based splits following ChromBPNet [60]. Within each split, all genes on a chromosome were assigned to the same training, validation, or test set (Table 2). Combining the TF assignments and gene splits gave 100 training configurations per model condition. These assignments were held constant across cellular contexts and model comparisons.

**Table 2.** Chromosome-based gene splits from ChromBPNet [60]. Chromosomes not listed in the test or validation columns were assigned to training.

| Split | Test chromosomes | Validation chromosomes |
|---|---|---|
| 1 | 1, 3, 6 | 8, 20 |
| 2 | 2, 8, 9, 16 | 12, 17 |
| 3 | 4, 11, 12, 15, Y | 7, 22 |
| 4 | 5, 10, 14, 18, 20, 22 | 6, 21 |
| 5 | 7, 13, 17, 19, 21, X | 10, 18 |

### TF-RISE model architecture

TF-RISE was implemented in PyTorch [61] to predict TF perturbation responses from the protein features *x*_*p*_ and DNA features *z*_*g*_.

Let *P*_train_ and *G*_train_ denote the sets of training TFs and training genes. For each training split, we defined *B*_*g*_ for each training gene by averaging its response over training TFs. For each training TF, we then defined *A*_*p*_ by subtracting *B*_*g*_ from the gene responses and averaging over training genes, giving

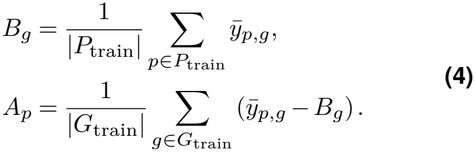

*B*_*g*_ and *A*_*p*_ were held fixed during training.

The gene and TF main-effect branches predicted these quantities from sequence features using

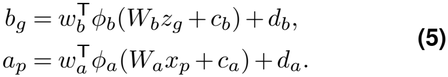

Each branch consisted of a 64-dimensional linear layer, followed by LayerNorm, GELU, and a linear layer with a scalar output [62, 63]. Here, *ϕ*_*b*_ and *ϕ*_*a*_ denote the corresponding LayerNorm–GELU operations, each with its own learned normalization parameters.

The TF–gene pair-dependent branch combined separate linear projections of the two embeddings through an elementwise product and computed its output as

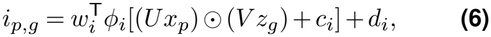

where *U* ∈ ℝ^64×2560^, *V* ∈ ℝ^64×3072^, and ⊙ denotes the Hadamard product. The two projections had no separate biases, and a single 64-dimensional bias was added after multiplication. The resulting vector was passed through LayerNorm and GELU, followed by a linear layer that produced a scalar output. LayerNorm used the default PyTorch settings.

For a TF and gene excluded from training, the full prediction was

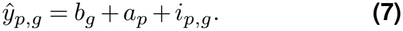

The *i* branch was trained to predict the residual after subtracting the observed training main effects *B*_*g*_ and *A*_*p*_ from the response, and its output was interpreted as a component dependent on the TF–gene sequence pair. During evaluation, *B*_*g*_ replaced *b*_*g*_ for training genes, and *A*_*p*_ replaced *a*_*p*_ for training TFs.

### Stagewise training and model selection

The branches were trained sequentially in the order *b, a*, and *i*, with only the current branch updated at each stage. All gradient updates used responses in *P*_train_ × *G*_train_. Writing ⟨·⟩_train_ for the unweighted mean over these training pairs, the three objectives were

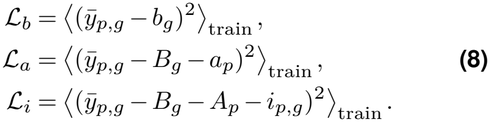

Each stage used a different validation set for model selection. The *b* branch was selected by the mean squared error (MSE) of *b*_*g*_ + *A*_*p*_ on training TFs and validation genes. The *a* branch was selected by the MSE of *B*_*g*_ + *a*_*p*_ on validation TFs and training genes. Finally, the *i* branch was selected by the MSE of the full prediction *b*_*g*_ + *a*_*p*_ + *i*_*p,g*_ on validation TFs and validation genes, using the previously selected *b* and *a* branches.

Each branch used an independent AdamW optimizer [64] with a learning rate of 10^−5^ and otherwise default PyTorch settings. Training continued for at most 1,000 epochs per branch and stopped after 10 consecutive epochs without a strict decrease in validation MSE. The initial state before training was included among the model-selection candidates, and the parameters with the lowest validation MSE were restored at the end of each stage.

At each epoch, training TFs and genes were shuffled independently and divided into blocks of 32 TFs and 256 genes. Each minibatch contained all 8,192 TF–gene pairs formed by one complete TF block and one complete gene block. We processed all combinations of complete blocks in random order. Incomplete blocks were omitted for that epoch. Each update minimized the MSE over the minibatch. Parameters and gradient calculations used 32-bit precision.

Linear and LayerNorm layers used the standard PyTorch initialization. Immediately before training the *a* and *i* branches, the weights and biases of their final linear layers were set to zero.

### Shuffled sequence assignments

We compared models using the correct sequence assignments with two controls in which either TF or TSS sequence assignments were shuffled. We first shuffled the order of TFs or genes separately within the training, validation, and test sets. We then shifted their feature vectors by one position along each shuffled list, assigning the last vector to the first member so that no original assignment remained. The shuffled assignments were kept fixed throughout training and evaluation.

Within each split, all conditions used the same response targets, data partitions, and observed main effects *B*_*g*_ and *A*_*p*_. Training settings were also identical, including initial states and minibatch orders.

### Prediction aggregation and performance evaluation

For each combination of a test TF group and a test gene set, four models were trained with seed 0 using different assignments of the remaining TF groups to training and validation. We averaged their predictions for each TF–gene pair in this shared test set.

Predictive performance was measured by Pearson’s correlation coefficient and the coefficient of determination. For observed values *y*_*j*_, predicted values *ŷ*_*j*_, and mean observed value 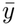 in the evaluation set, we calculated

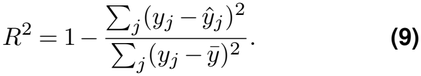

Combining each of the five TF groups with each of the five test gene sets gave 25 blocks of TF–gene pairs. We calculated the metrics within each block and across all pairs pooled together. For the branch comparison in Supplementary Fig. S1b, we evaluated the successive predictions *b, b* + *a*, and *b* + *a* + *i* against the original response values.

To assess prediction beyond TF and gene main effects, we also evaluated residual responses obtained by double-centering within each of these 25 blocks. For a matrix *Y* and block *q* = *P*_*q*_ × *G*_*q*_, the transformation was

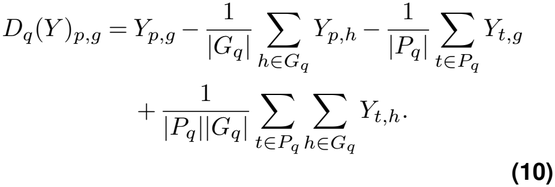

Observed responses and full predictions (*b* + *a* + *i*) were double-centered separately using this transformation. Pearson’s *r* and *R*^2^ were then calculated using these residuals, both within each block and across all TF–gene pairs from the 25 blocks.

### Effects of integrating cellular contexts on prediction

To evaluate the effect of integrating cellular contexts, we constructed a shared-response matrix for every nonempty subset *S* of the seven contexts, giving 2^7^ − 1 = 127 subsets. The TF and gene sets, sequence features, partitions, and training settings were fixed across subsets. For each *S*, we averaged each TF–gene pair’s responses and used these averages to train the correct-pairing model and both sequence-permutation controls.

For the analysis in Fig. 3a,b, we evaluated predictions across all TF–gene pairs against the mean responses from the same cellular contexts used for training. We then averaged the performance metrics equally across all combinations containing the same number of contexts.

For the analysis in Fig. 3c,d, we selected three of the seven cellular contexts for evaluation and excluded them from training and model selection. We used models trained on every combination of one to four of the remaining contexts. Their full predictions were evaluated across all TF–gene pairs against the mean responses from the three evaluation contexts. This analysis was repeated for all 35 ways of selecting the three evaluation contexts. For each number of training contexts, we averaged the performance metrics equally across all combinations of training and evaluation contexts. For Supplementary Fig. S4, we repeated the evaluations in Fig. 3b and 3d using double-centered residuals pooled across the 25 test blocks, as in Fig. 2d.

### Comparison of sequence encoders

We compared four DNA encoders using ESM-C 6B as the protein encoder and ten protein encoders using AlphaGenome as the DNA encoder (Supplementary Fig. S2). All comparisons used the same seven-context response matrix, 510 TFs, 6,531 genes, and TF and gene partitions as the main analysis. The prediction model architecture and training procedure were unchanged except for the input dimensions. The pretrained sequence encoders remained fixed. For each TF–gene pair, we averaged predictions from the four seed 0 models for which both the TF and the gene were assigned to validation. Across the five chromosome-based splits, 2,401 genes were assigned to validation. We calculated raw and residual metrics for the 25 validation blocks and pooled across the 1,224,510 pairs.

The DNA comparison included Enformer [26], Borzoi [27], AlphaGenome, and the post-trained 650-million-parameter Nucleotide Transformer v3 (NTv3) model [65]. Input sequences were centered on the same TSS coordinates and used the reference-genome orientation without reverse-complement averaging. Enformer received 196,608 bp, and its final trunk representations were averaged over the four central 128-bp bins to obtain 3,072 features. For Borzoi, we used the human replicate-0 model with 524,288-bp input sequences. We extracted trunk representations after the final GELU and before the output heads, then averaged them over the 16 central 32-bp bins to obtain 1,920 features. AlphaGenome and NTv3 each received 1,048,576 bp. For NTv3, we set the species condition to human and averaged the representations after the deconvolution stage within each of the four central 128-bp intervals and then across intervals, yielding 1,536 features. For all four encoders, representations corresponding to the central 512 bp were averaged, although the input sequence lengths differed. Features were stored in 32-bit floating-point format without additional normalization.

The protein comparison included three ESM-C models (300M, 600M, and 6B) [57], ESM-DBP [66], and six ESM-2 models (8M, 35M, 150M, 650M, 3B, and 15B) [34]. ESM-C features had 960, 1,152, and 2,560 dimensions, respectively. ESM-DBP features had 1,280 dimensions. The six ESM-2 models produced 320, 480, 640, 1,280, 2,560, and 5,120 dimensions, respectively. Each model received the same full-length TF protein sequence in a single forward pass. Final-layer representations were averaged over all residues after excluding special tokens. ESM-C and ESM-DBP inference used single precision. ESM-2 inference used bfloat16, and residue representations were averaged with double-precision accumulation. All final feature vectors were stored in single precision and used without further normalization or dimensionality reduction.

### Comparison with existing perturbation-response prediction methods

We compared TF-RISE with GenePert [67], GEARS [17], TxPert [24], and CPA [16] (Supplementary Fig. S3). These comparisons evaluated responses to held-out TF perturbations for genes whose responses were available during training. All methods used the same seven-context mean response matrix and the same 100 combinations of TF and gene partitions. Within each partition, models were fitted to responses for training TFs and training genes, and the output genes were restricted to that training-gene set. For GEARS, TxPert, and CPA, we added a single all-zero response profile as the unperturbed control. These methods were therefore applied to mean perturbation responses rather than individual-cell expression profiles.

We followed the official GenePert implementation [67] for the ridge regression settings, feature normalization, and penalty candidates. Inputs were the published 3,072-dimensional GenePT embeddings [68] generated by text-embedding-3-large from NCBI gene and UniProt protein summaries. The ridge penalty was selected to minimize the MSE for validation TFs across training genes.

We used the official GEARS architecture, loss function, training settings, and Gene Ontology prior. The coexpression graph was constructed from training response profiles and the zero-response control. For model selection, we retained the default validation MSE over the top 20 genes per perturbation, but ranked genes by absolute response instead of differential-expression test statistics. For perturbed profiles, the default nonzero filter excluded genes with zero response from the training loss.

TxPert used the publicly available Exphormer-MG configuration with STRING and Gene Ontology graphs and the optimizer settings from the official implementation. Models were trained for 20 epochs with a batch size of 64. We evaluated the initial model and the checkpoint after each epoch, selecting the one with the lowest MSE for validation TFs across training genes. Test predictions used the zero-response control and the identity of the held-out TF.

CPA was evaluated with either the 2,560-dimensional ESM-C 6B features or the same 3,072-dimensional GenePT features used by GenePert. In both cases, TF embeddings were normalized to unit Euclidean norm and held fixed. We used the nonvariational model configuration and optimizer hyperparameters from the official CPA tutorial for the Norman dataset. We used a Gaussian reconstruction loss to handle both positive and negative responses and assigned the same context label to all profiles. We added the parameters of the layer mapping TF features into the CPA latent space to the autoencoder optimizer.

CPA models were trained with a batch size of 128 for at most 100 epochs. We evaluated MSE for validation TFs across training genes every five epochs, including epoch 0, and selected the checkpoint with the lowest validation MSE. Training stopped after at least 60 epochs if no improvement had occurred for 20 epochs. Predictions were the Gaussian decoder means obtained from the encoded zero-response control, the held-out TF embedding, and the shared context embedding.

The comparison methods used validation TFs and training genes for model selection, whereas the TF-RISE *i* branch used validation TFs and validation genes. TF-RISE and its shuffled controls used *B*_*g*_ + *a*_*p*_ + *i*_*p,g*_ for prediction. For each method and TF–gene pair, we averaged predictions from all models in which the TF was in the test set and the gene was in the training set. Raw and residual Pearson’s *r* and *R*^2^ were calculated within the same 25 blocks and across all pairs, as described above.

### Sequence attribution

Sequence attributions were calculated for the *i* branch of models trained with the correct sequence assignments on the seven-context mean response. For each TF–gene pair (*p, g*) and random seed *s*, we averaged the *i*-branch outputs of the four models sharing its test TF group and test gene set,

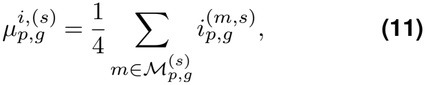

where 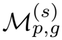 denotes these four models. We differentiated this mean output with respect to the stored sequence features and multiplied the resulting gradients by the corresponding encoder Jacobians. This calculation yielded gradients over the full protein sequence and the entire 1,048,576-bp DNA input.

Let *X*_*ℓk*_ denote the one-hot input at position *ℓ* and letter *k*, with *K* = 20 standard amino acids for proteins or *K* = 4 nucleotides for DNA. At each sequence position, we subtracted the mean gradient across the *K* possible letters from each letter-specific gradient to account for the sum-to-one constraint of one-hot encoding [69]. We then used the corrected gradient for the observed letter as its signed attribution score.

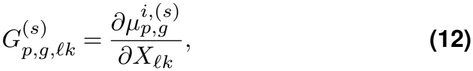

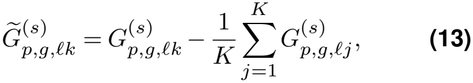

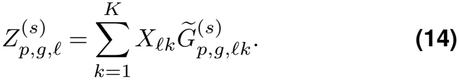

Positions containing X in protein sequences or N in DNA sequences were retained in the encoder inputs and excluded from attribution evaluation.

For the attribution analyses in Figs. 4a,b,d and 5, we used models trained with 100 different random seeds. For each TF–gene pair and sequence position, we multiplied the signed attribution scores from every pair of different seeds and averaged the resulting 4,950 products,

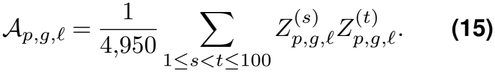

We used this score to reduce the influence of training randomness and emphasize attributions that were consistent across seeds [70].

### Comparison of DNA attributions with regulatory annotations

cCREs were taken from the human GRCh38 SCREEN v4 registry [43]. We examined PLS, pELS, dELS, and the union of all eight registry classes (PLS, pELS, dELS, CA-H3K4me3, CA-CTCF, CA-TF, CA, and TF).

For each TF–gene pair, we used AUROC to compare nucleotide-level attribution scores in each annotation class with scores outside all cCREs in the same input sequence.

Pair-level AUROCs were averaged equally over the 510 TFs for each gene (Fig. 4a). We repeated the all-cCRE comparison separately for positions at absolute distances of [0, 1), [1, 10), [10, 100), and ≥ 100 kb from the TSS (Fig. 4b).

For Fig. 4d, we used nucleotide-level DNA attribution scores for the ATF4–TRIB3 pair. We plotted these scores over the 20-kb region centered on the TRIB3 TSS, together with ENCODE ATF4 ChIP-seq profiles from K562 and HepG2 and Ensembl release 114 gene annotations [55]. We assessed overlap with ATF4 binding using the ENCODE peak calls. We also determined whether the strongest attribution peak near the TRIB3 TSS fell within the ATF4-responsive promoter element characterized by Örd et al. [49].

### DNA motif discovery and matching

Motif discovery included all 72 of the 510 TFs whose gene symbols exactly matched those of human TFs in HOCOMOCO v14 CORE [46]. We used the primary motif designated by HOCOMOCO for each TF as the reference. Using the observed responses averaged across the seven cellular contexts, we removed TF and gene mean effects across all 510 TFs and 6,531 genes to obtain residual responses. For each TF, we selected the 250 genes with the largest absolute residual responses for motif discovery.

For each selected TF–gene pair, we averaged the signed, corrected gradients for A, C, G, and T across the 100 training seeds. The gradients and corresponding one-hot DNA sequences from the 20-kb region centered on the TSS were supplied to TF-MoDISco. We used modisco-lite version 2.4.0 with default settings [44, 45]. We ranked all patterns by the number of short DNA segments (seqlets) grouped into each pattern, from highest to lowest.

Patterns were compared with the 1,595 motifs in HOCOMOCO v14 CORE using Tomtom from MEME Suite version 5.5.9 with default scoring settings [71, 72]. We calculated the fraction of all 72 TFs with a match to their primary reference motif (Tomtom *q <* 0.01) as the number of top-ranked patterns considered increased from 1 to 50. For comparison, we shuffled the pattern order within each TF 10,000 times and calculated the median recovery fraction at each rank (Fig. 4c).

### Protein-region annotations and attribution evaluation

IDRs were predicted from full-length TF sequences using the V3 network of metapredict version 3.0.2 with default settings [73, 74]. IDR predictions were available for 508 TFs, as metapredict did not support the two sequences containing X. Of the 508 TFs, 462 contained both IDR and non-IDR residues and were included in the IDR AUROC analysis.

Regions necessary for transcriptional activation and repression were obtained from Supplementary Tables S4 and S5 of DelRosso et al., respectively [7]. We retained annotations only when both the necessary peptide and its reported parent fragment matched the input TF sequence uniquely and exactly. Within each TF, we combined the necessary regions separately for activation and repression. For each TF and function, at least one residue in the matched parent fragments had to lie outside these regions. This excluded SETDB1 from the RD set, leaving 16 TFs with AD annotations and 36 with RD annotations.

From the ligand (LIG) category of ELM [51], we selected human short linear motifs with experimentally supported roles in protein–protein interactions. We used the reported motif positions for the 13 TFs whose full-length sequences were identical to those of the source proteins. For DNA-binding domains, we annotated 63 TFs using TFClass domain sequences [52] that exactly matched a segment of the corresponding TF protein.

For each annotation, we compared attribution scores in annotated regions with those in the rest of the same full-length TF sequence. We calculated residue-level AUROC for each TF–gene pair and averaged the values equally over all 6,531 genes for each TF (Fig. 5a).

For Fig. 5b, we averaged the predicted TF–gene pair-dependent term (*i*) across the 100 training seeds for each pair. Within each TF and gene test fold, genes were ranked by the absolute value of this mean and divided into five groups of approximately equal size. For each of the five annotations, we averaged pair-level AUROCs over genes within each group, then equally across the five folds and finally across TFs.

We selected ATF4 because its fragment had the highest reporter activity before deletion among the fragments assayed for the 16 TFs with AD annotations [7]. We averaged its pair-level attribution scores equally over all 6,531 genes and plotted the profile for the assayed fragment alongside the IDR and the AD segment mapped by deletion scanning (Fig. 5c).

## Declarations

### Ethics approval and consent to participate

This study reanalyzed previously published, publicly available datasets from human cell lines. No new human participants were recruited or biological samples collected.

### Consent for publication

Not applicable.

### Availability of data and materials

The implementation and analysis code for TF-RISE are available on GitHub (https://github.com/3254c/TF-RISE_code). The single-cell CRISPRi Perturb-seq datasets used in this study are publicly available as follows. The K562 genome-scale and RPE1 essential-scale datasets [8] are available from Figshare+ (https://doi.org/10.25452/figshare.plus.20029387), with raw sequencing data deposited in the Sequence Read Archive (SRA) under BioProject PRJNA831566. The HepG2 and Jurkat datasets [9] are available from the Gene Expression Omnibus (GEO) under accession number GSE264667. The KOLF2.1J human induced pluripotent stem cell dataset [10] is available from Figshare+ (https://doi.org/10.25452/figshare.plus.27261219), with raw sequencing data deposited in the SRA under BioProject PRJNA1173491. The HCT116 and HEK293T X-Atlas/Orion datasets [11] are available from Figshare+ (https://doi.org/10.25452/figshare.plus.29190726) and Hugging Face (https://huggingface.co/datasets/Xaira-Therapeutics/X-Atlas-Orion).

The HOCOMOCO v14 motif collection is available from Zenodo (doi:10.5281/zenodo.23678521). The ATF4 ChIP-seq data used in Fig. 4d are available from ENCODE under accessions ENCSR044UJJ (K562) and ENCSR288ZFV (HepG2).

### Funding

This work was supported by grants awarded to T.S. by the Japan Society for the Promotion of Science (JSPS) through the Grant-in-Aid for Transformative Research Areas (Platforms for Advanced Technologies and Research Resources) (grant no. 22H04925), the Grant-in-Aid for Transformative Research Areas (A) (grant no. 23H04938), and the Grant-in-Aid for Scientific Research (B) (grant no. 26K03026). The Japan Agency for Medical Research and Development (AMED) provided additional support for this work through grants to T.S. under the Core Research for Evolutional Science and Technology (grant no. JP26gm2010002), the Project Promoting Support for Drug Discovery (grant no. JP26nk0101112), Brain/MINDS Health and Diseases (grant no. JP26wm0625519), the Interdisciplinary Cutting-edge Research (grant no. JP26wm0325068), the Moonshot R&D Program (grant no. JP26zf0127012), the Advanced Genome Research and Bioinformatics Study to Facilitate Medical Innovation (GRIFIN) (grant no. JP26tm0424226), and the Medical Research Support Program (grant no. JP266f0137003). The Japan Science and Technology Agency (JST) also supported this work through its Moonshot R&D Program (grant no. JPMJMS2025 to T.S.).

This work was also supported by AMED through P-PROMOTE (grant no. 24ama221609h0001 to Y.K.) and PRIME (grant no. 25gm7010014h0001 to Y.K.), by the National Cancer Center Research and Development Fund (grant no. 2024-A-6 to Y.K.), and by JSPS KAKENHI Grant Number JP26KJ1165 (to C.M.).

Further support came from the Medical Research Center Initiative for High Depth Omics and Multilayered Stress Diseases at the Institute of Science Tokyo. Supercomputing resources were provided by the Shirokane supercomputer at the Human Genome Center, the University of Tokyo, and the TSUBAME4.0 supercomputer at the Institute of Science Tokyo.

### Authors’ contributions

CM: Conceptualization, Methodology, Software, Formal analysis, Investigation, Data curation, Validation, Visualization, Writing - original draft, Writing - review & editing.

YK: Conceptualization, Methodology, Supervision, Project administration, Writing - review & editing.

SY: Methodology, Writing - review & editing.

ZL: Methodology, Writing - review & editing.

SH: Methodology, Writing - review & editing.

TS: Methodology, Supervision, Project administration, Writing - review & editing, Resources, Funding acquisition.

## Supplementary Information

### Supplementary Figures

**Figure S1.**
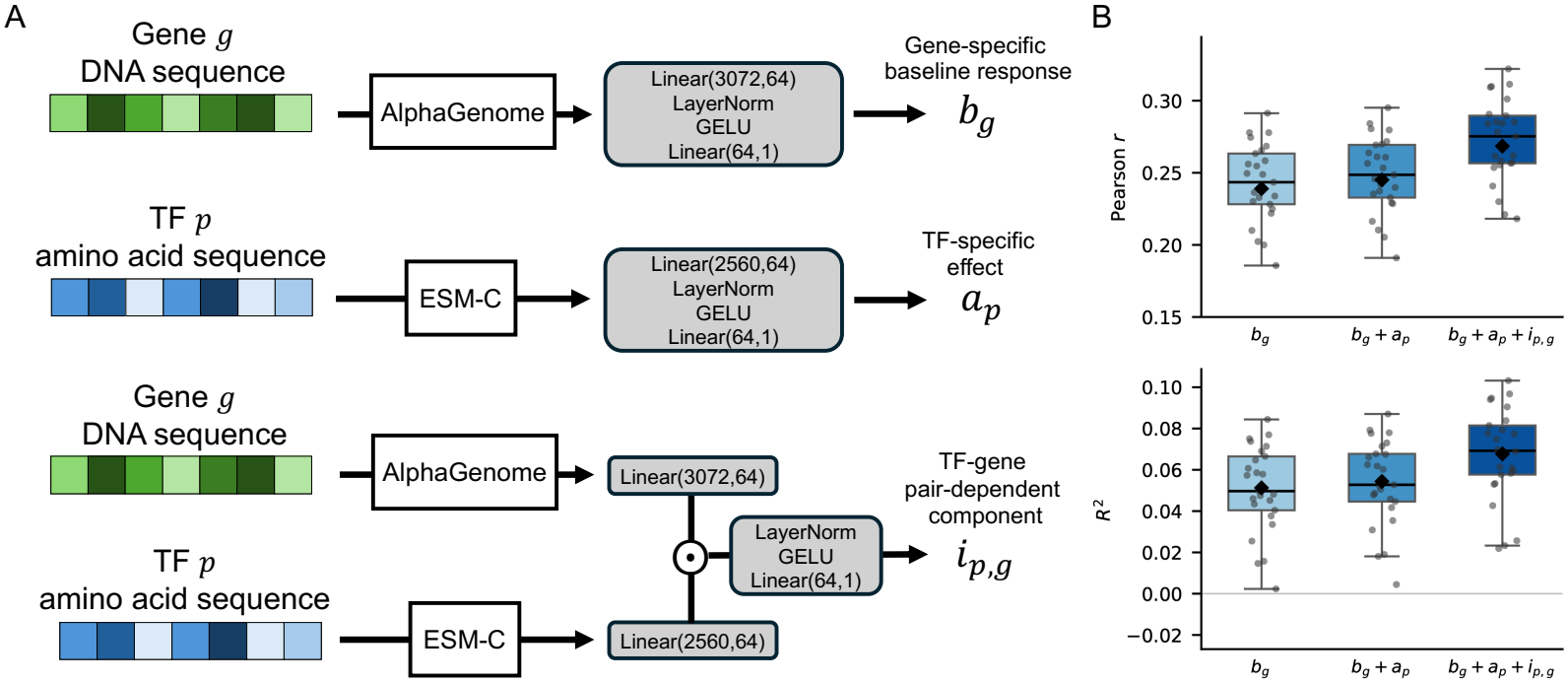
Contribution of model components to prediction of shared TF perturbation responses. For each evaluated pair, both the TF and the gene were excluded from training. **A**, TF-RISE model architecture, comprising a gene-specific term (*b*_*g*_), a TF-specific term (*a*_*p*_), and a TF–gene pair-dependent term (*i*_*p,g*_). **B**, Pearson *r* and *R*^2^ for predictions from *b, b* + *a*, and *b* + *a* + *i*.

**Figure S2.**
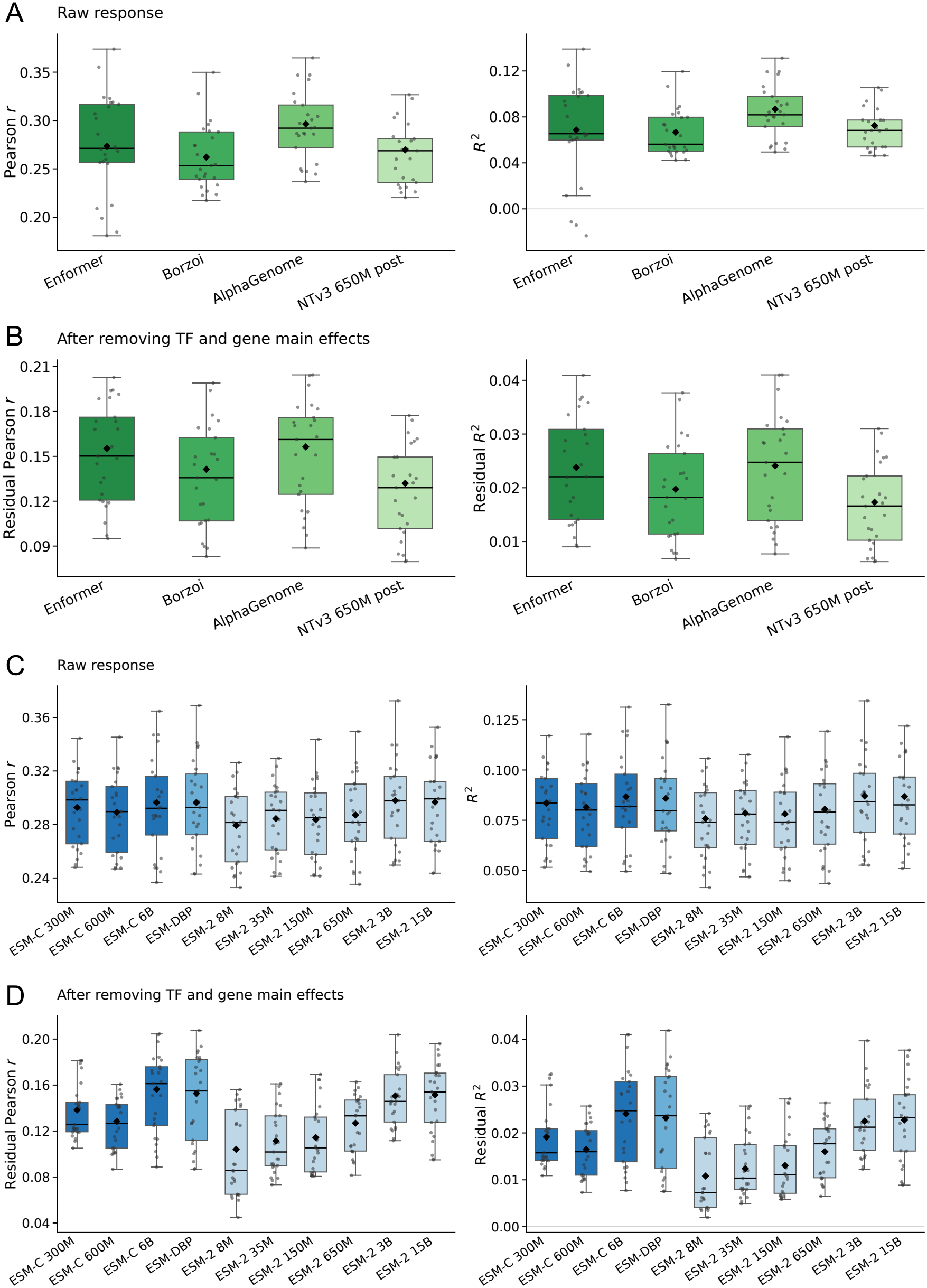
Prediction of shared TF perturbation responses using different sequence encoders. All panels show seed 0 validation predictions for 510 TFs and 2,401 genes. Points show the 25 combinations of five GraphPart TF groups and five chromosome-based validation sets. Black diamonds show metrics pooled across all 1,224,510 pairs. **A**, Pearson *r* and *R*^2^ for DNA encoders, using ESM-C 6B as the protein encoder. **B**, Residual Pearson *r* and *R*^2^ for DNA encoders after removing TF and gene mean effects. **C**, Pearson *r* and *R*^2^ for protein encoders, using AlphaGenome as the DNA encoder. **D**, Residual Pearson *r* and *R*^2^ for protein encoders.

**Figure S3.**
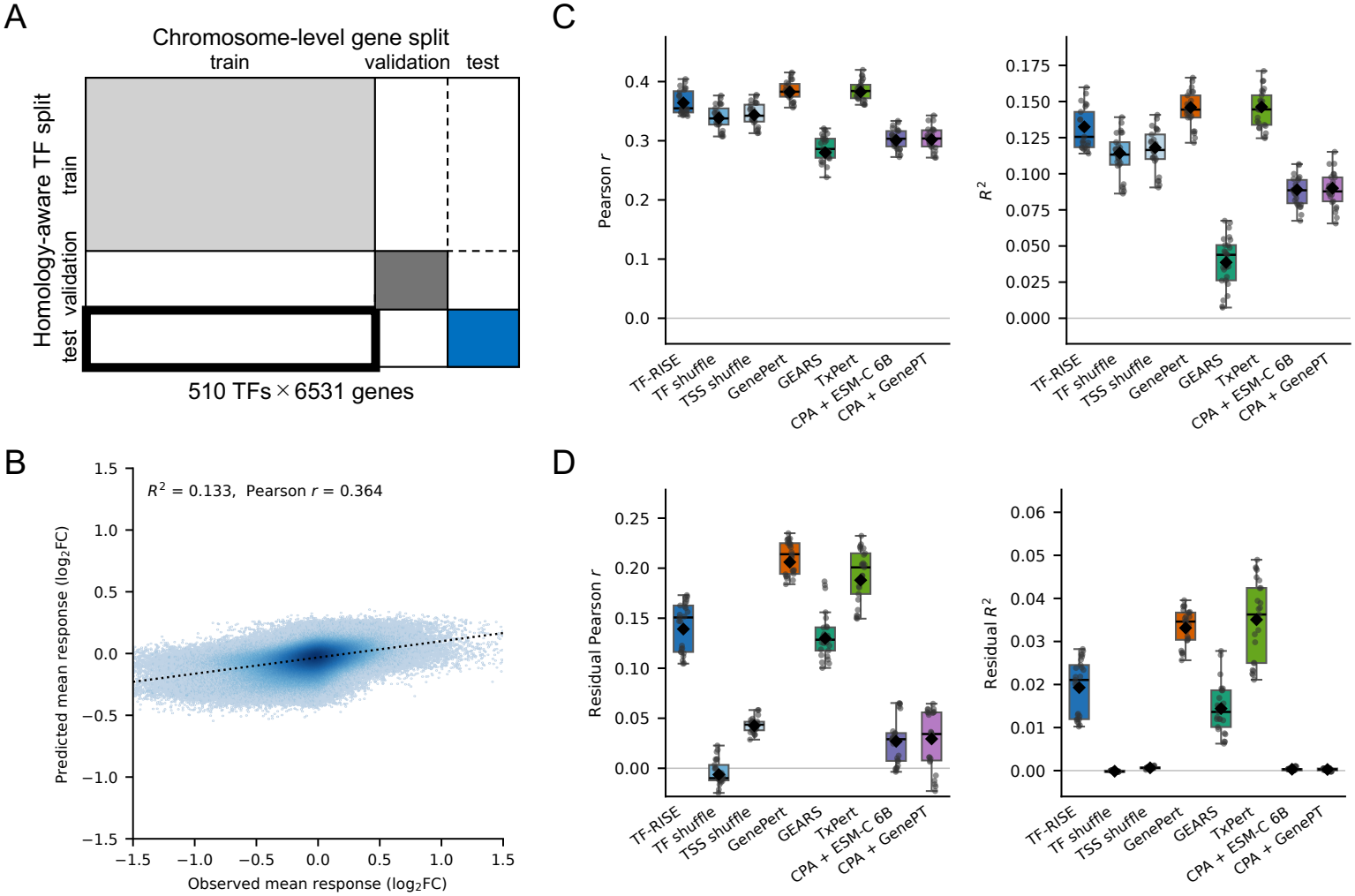
Prediction of shared responses for held-out TFs paired with genes included in training. **A**, Evaluation design for held-out TFs paired with genes included in training. **B**, Observed shared responses versus TF-RISE predictions for 510 TFs and 6,531 genes. **C**, Pearson *r* and *R*^2^ for TF-RISE, controls with shuffled TF or TSS sequence assignments, and existing perturbation-response methods. CPA was evaluated using either ESM-C 6B or GenePT embeddings. **D**, Residual Pearson *r* and *R*^2^ after removing TF and gene mean effects.

**Figure S4.**
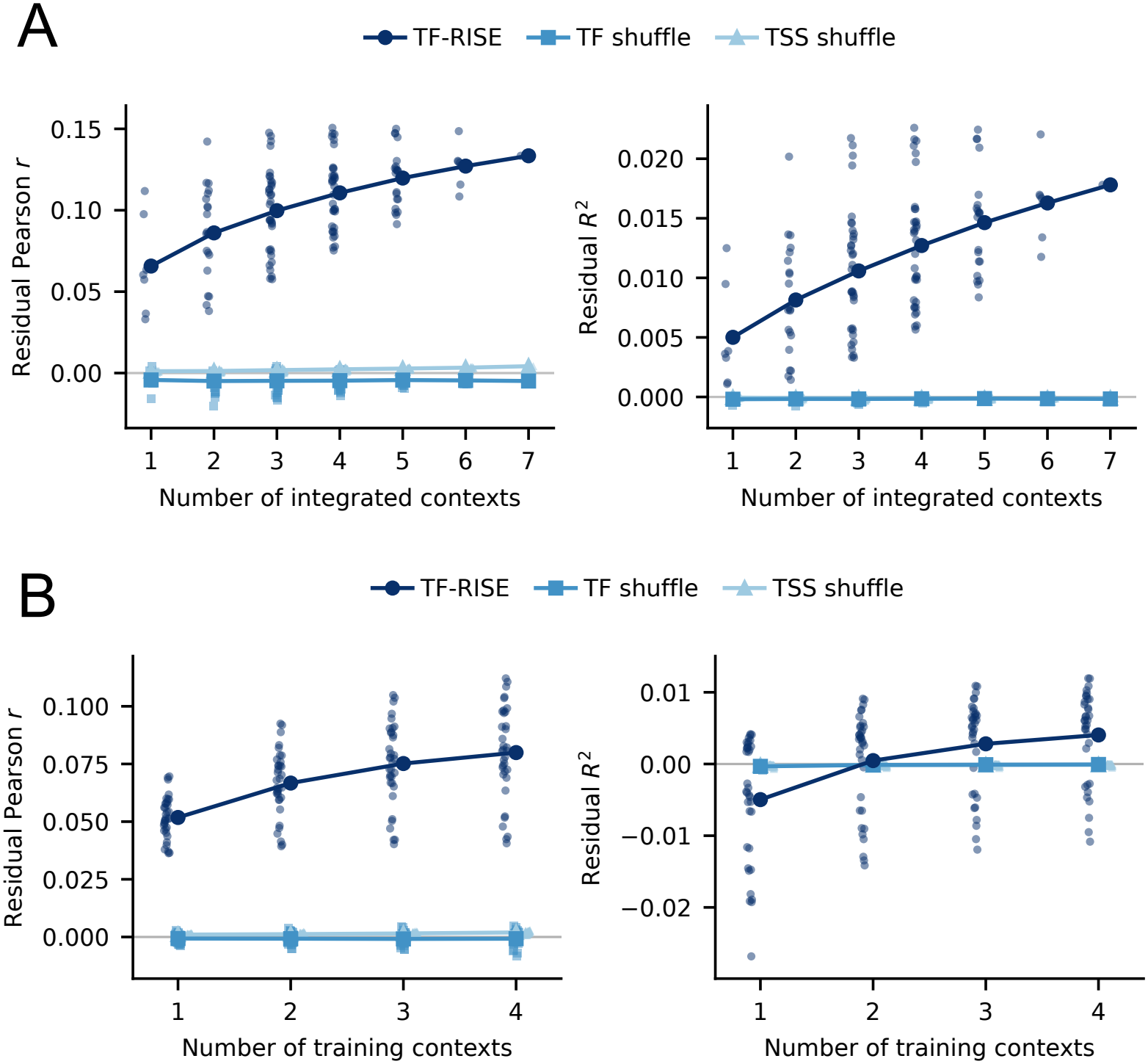
Prediction of residual TF perturbation responses as the number of training contexts increases. **A**, Residual Pearson *r* and *R*^2^ for predictions of responses averaged across one to seven cellular contexts. For each combination, the same contexts were used for training and evaluation. **B**, Residual Pearson *r* and *R*^2^ for models trained on one to four contexts and evaluated against responses averaged across three held-out contexts.

